# FeMMe: A Female-Based Musculoskeletal Model of the Lower Limb

**DOI:** 10.64898/2026.12.04.771121

**Authors:** Yoni Gouka, Judit Cueto Fernandez, Anne K. Silverman, Eline van der Kruk

## Abstract

Opensource lower-limb musculoskeletal models are predominantly based on male anatomy and are typically scaled linearly to female participants. Such scaling cannot account for sex-specific differences in pelvic and hip geometry, segment mass distribution, and muscle properties, which may bias estimates of joint loading and muscle function in women. This short communication presents FeMMe, a female-based lower-limb musculoskeletal model for OpenSim. FeMMe adopts the modelling approach of a widely used male-based OpenSim model but is derived from magnetic resonance images of a female participant. Bone geometry, joint coordinate systems, segment inertial properties, muscle paths, and maximum isometric forces were derived from MR images, and a skin marker set was defined from a standing 3D body scan of the same participant. To demonstrate its use, FeMMe and the male-based model were both scaled to a second female participant and compared with a fully personalised skeletal model of this participant during sit-to-walk. Scaled FeMMe reproduced the hip and ankle kinematics of the Personalised model more closely than the male-based model. FeMMe is freely available (https://github.com/BODIES-Lab-TU-Delft/FeMMe-msk-Model) as a female alternative to the male-based model. Its generalisability across women remains to be established.

## 1. INTRODUCTION

Musculoskeletal models are widely used to estimate quantities that cannot be measured directly, such as joint moments and muscle forces (Andersen, 2021). Building a personalised model from medical images is time-consuming, and so most studies instead scale a generic model to individual participants. The most common generic OpenSim lower-limb models, such as gait2392 (Delp et al., 1990), the lower-limb model of Arnold et al. (2010) and the RajagopalLaiUhlrich2023 model (RAJAG; Lai et al., 2017; Rajagopal et al., 2016; Uhlrich et al., 2022), are largely based on male data. Their skeletal geometry, segment inertial properties, and muscle paths derive from male participants or specimens (Table 1). Female participants are therefore typically represented by a linearly scaled male model.

**Table 1:** Comparison of the lower-extremity model construction of FeMMe and RAJAG (Lai et al., 2017; Rajagopal et al., 2016; Uhlrich et al., 2022).

| **Property** | **RAJAG** | **FeMMe** |
|---|---|---|
| *Skeleton basis* | Digitised bones of one adult male, with dimensions of a 170 cm male (Arnold et al., 2010; Delp et al., 1990). | Digitised bones from MR images of one female participant (29 y, 171 cm, 64.5 kg) using TotalSegmentator (D’Antonoli et al., 2025), refined manually. |
| *Joint definitions* | Joint coordinate systems and centres defined on the bones of one 170 cm male (Arnold et al., 2010; Delp et al., 1990). Knee joint based on average cadaveric knee motion (Walker et al., 1988), building on earlier measurements in 14 cadaveric knees (sex and age not reported) compared with 8 male participants (23-41y; Walker et al., 1985). Tibial translations revised by Lai et al. (2017). Ankle, subtalar and metatarsophalangeal joint axes defined by Delp et al. (1990) based on Inman (1976). | Joint centres and axes identified from the MR derived female bone geometries (29 y, 171 cm, 64.5 kg) with STAPLE (Modenese & Renault, 2021). As in RAJAG, patellofemoral kinematics were prescribed as spline functions of knee flexion angle (Arnold et al., 2010), here manually adjusted to the FeMMe femur. |
| *Segment masses and inertia tensors* | Estimated from anthropometric measurements of five males (26 ± 3 y, 177 ± 3 cm, 70.1 ± 7.8 kg; Anderson & Pandy, 1999), using regression equations based on stereophotogrammetric measurements of 31 living males (McConville et al., 1980), a method validated against male cadaver data (Chandler et al., 1975). Scaled by a factor of 1.056 to a total body mass of 75 kg. | Computed from bone, muscle and fat/skin mesh volumes of the one female (29 y, 171 cm, 64.5 kg) participant, using literature tissue densities (Supplementary Material, S3). |
| *Origo & Insertion* | Defined from bone models of one male specimen, with dimensions of a 170 cm male (Delp et al., 1990). Knee muscles adjusted to match measured knee moment arms measured in 15 cadaveric specimens (14 male, 1 female, 41-69 y; Buford et al., 1997). Paths of gluteus medius and gluteus minimus and tensor fasciae latae adjusted to match hip moment arms of one male skeleton (Dostal et al., 1986; Neumann, 2010), a finite element model of one female (27 y; Blemker & Delp, 2005) and one male cadaver (85 yr; Carbone et al., 2015). | Defined from MR images of one female (29 y, 171 cm, 64.5 kg) participant (Wesseling et al., 2016a, 2016b). |
| *Muscle paths* | Muscle paths (origins, insertions and via points) were adopted from Delp et al. (1990; one 170 cm male). Wrapping surfaces and via points were added on the same bones by Arnold et al. (2010), partly adapted from Arnold et al. (2000; 1 female, 2 males, 7-27 y). Ellipsoidal wrapping surfaces replaced by cylindrical wrapping surfaces. Wrapping surfaces of knee muscles adjusted to match knee moment arms measured in 15 cadaveric specimens (14 males, 1 female, 41-69 y; Buford et al., 1997). | Via points defined from MR images of one female participant (29 y, 171 cm, 64.5 kg); number of via points and wrapping surfaces adopted from scaled RAJAG. Wrapping spheres of iliacus and psoas fitted to the MR images (Wesseling et al., 2016a). |
| *OFL/TSL* | OFL: Mean value of 21 cadaveric specimens (9 male, 12 female, 83 ± 9 y, 168.4 ± 9.3cm, 82.7 ± 15.3 kg; Ward et al., 2009). OFL of the vasti were updated based on in vivo micro endoscopy measurements of six adults (2 males, 4 females, 30 ± 6 y; Chen et al., 2016). TSL: set such that normalised fibre length in a reference pose matched the mean of Ward et al. (2009). TSL was updated to reduce passive force (Lai et al., 2017). | Normalised operating conditions mapped from RAJAG to FeMMe geometry using MuscleParamOptimizer (Modenese et al., 2016), and adjusted to a normalised fibre length of one at the corresponding joint angle in RAJAG (Hainisch et al., 2012; Winby et al., 2008). No female-specific data used. |
| *F<sub>iso,max</sub>* | Total lower-limb muscle volume was predicted with the regression on the product of height and body mass reported by Handsfield et al. (2014), based on in vivo MR images of 24 adults (8 females, 16 males; 25.5 ± 11.1 y; 171 ± 10 cm; 71.8 ± 14.6 kg). For the model (170 cm, 75 kg), this total volume was distributed over the individual muscles using the mean volume fractions from the same study. σ<sub>0</sub><sup>m</sup> *= 60 N/cm².* | Calculated from muscle volumes segmented manually from MR images of one female participant (29 y, 171 cm, 64.5 kg) (3D Slicer; Fedorov et al., 2012). PCSA calculated as muscle volume divided by OFL. σ<sub>0</sub><sup>m</sup> *= 60 N/cm²* (Rajagopal et al., 2016). |

*F<sub>iso,max</sub>, maximum isometric muscle force; MR, magnetic resonance; OFL, optimal fibre length; TSL, tendon slack length; PCSA, physiological cross-sectional area; σ<sub>0</sub><sup>m</sup>, muscle specific tension (60 N/cm²).*

Linear scaling assumes that differences between individuals can be captured by segment-wise scaling factors. Sex differences in lower-limb anatomy, however, are not proportional. Women generally have a wider pelvis, producing a greater Q-angle (Brattström, 1964; Hewett et al., 2006), and muscle mass distribution and physiological cross-sectional area (PCSA) also differ between sexes (Maarleveld et al., 2025; Smith & Mittendorfer, 2015; Smith & Smith, 2002). Muscle moment arms likewise do not scale linearly with body size (Steininger et al., 2026), which, together with joint centre location, affect the estimated joint moments and muscle forces (Lenaerts et al., 2009).

Female-specific models have only recently emerged. Stansfield and Kainz (2026) presented a model representing the average geometry of 25 women, which retains the segment inertial properties of the male-based model. To our knowledge, no female model based on a single individual’s anatomy, including segment inertial properties and a marker set, is yet available for use in existing workflows.

This short communication presents FeMMe, a lower-limb OpenSim musculoskeletal model based on Magnetic Resonance (MR) images of a single female participant, and makes it freely available (*https://github.com/BODIES-Lab-TU-Delft/FeMMe-msk-Model*). An earlier version of this model was described in an MSc thesis (Gouka, 2025). FeMMe is intended as a female-based alternative to RAJAG, not as a definitive female model. Its use in a standard workflow is demonstrated by scaling FeMMe and RAJAG to a second, independent female participant. This comparison is intended to illustrate how the outputs of FeMMe and RAJAG differ in practice, not to establish which model is more accurate across women in general.

## 2. METHODS

### 2.1 Participants and data

Data were obtained from eight young adult females (age 28.1±2.8 y, height 172.8±4.4 cm, weight 63.5±6.0 kg, body fat 29.1±5.1%) in a parallel study (Cueto Fernandez et al., 2026). The dataset comprised MR images (resampled to 1x1x3 mm voxels), a 3D surface scan (Vitronic), marker trajectories (Qualisys, 100 Hz), ground reaction forces (Kistler, 500 Hz), and surface electromyography (EMG; Cometa, 2 kHz) of a static trial and sit-to-walk trials. The participant whose height, weight and body fat percentage were closest to reference values for females aged 20-35 years (Stein et al., 2024) was used to develop the FeMMe model (Supplementary Material S2).

### 2.2 Model Development

FeMMe was built in OpenSim Creator 0.7.3 (Kewley et al., 2026) from the participant’s MR images (Fig. 1a). Bone geometries were segmented from the MR images using TotalSegmentator (D’Antonoli et al., 2025), refined manually, and processed with the STAPLE toolbox (Modenese & Renault, 2021) to identify anatomical landmarks and define joint coordinate systems. The model has 20 degrees of freedom (DOF): a 6-DOF joint between pelvis and ground and, per leg, a 3-DOF hip and 1-DOF knee, ankle, subtalar and metatarsophalangeal joints. Patellofemoral kinematics were adopted from RAJAG (Arnold et al., 2010) and adjusted to the FeMMe femur. Segment masses, centre of mass locations, and inertia tensors were computed from bone, muscle, and fat/skin meshes, segmented in 3D Slicer (Fedorov et al., 2012), using literature tissue densities (Supplementary Material S3).

**Fig. 1:**
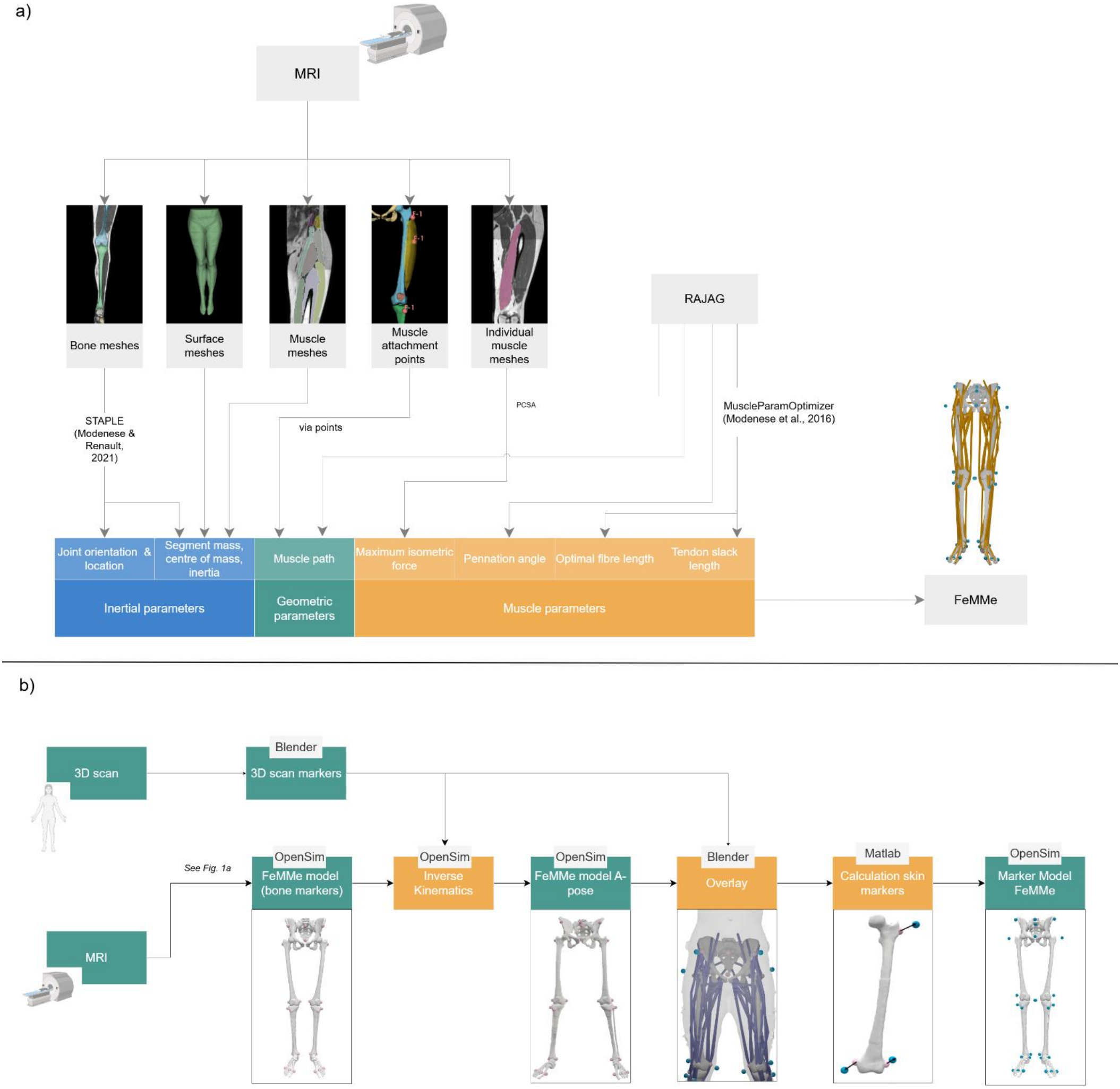
a) An overview of the development of the FeMMe model, as described in Section 2.2. b) An overview of the development of the FeMMe marker model. Bony landmarks (pink) were obtained from STAPLE (Modenese & Renault, 2021) on the MRI-based geometry. Inverse kinematics brought the model into the A-pose of the 3D surface scan, after which the model was overlaid on the scan and the skin markers (blue) were calculated relative to three reference bone markers and transferred back to the neutral pose. Green boxes indicate data and models, orange boxes indicate processing steps.

Eighty muscle–tendon units were included with muscle paths from the MR images (Wesseling et al., 2016a, 2016b). Wrapping surfaces were adopted from RAJAG, except for iliacus and psoas, whose wrapping spheres were fitted to MR-annotated points (Wesseling et al., 2016a). Maximum isometric forces were derived from MR-based muscle volumes (Table 1). Optimal fibre and tendon slack lengths were mapped from RAJAG using MuscleParamOptimizer (Modenese et al., 2016). The left leg was mirrored to obtain a bilaterally symmetric model, in line with RAJAG; an asymmetric version is also available (*https://github.com/BODIES-Lab-TU-Delft/FeMMe-msk-Model)*.

### 2.3 Marker Set

Unlike RAJAG, FeMMe includes a marker set based on the participant’s own anatomy, derived from her 3D surface scan acquired with markers attached (Fig. 1b). The model was brought into the pose of the surface scan with inverse kinematics (IK) in OpenSim (Seth et al., 2018) and overlaid on the scan in Blender 4.5 (Blender Development Team, 2026). The offset of each skin marker from its corresponding bony landmark was expressed in a local frame defined by three bony landmarks and transferred back to the neutral pose.

### 2.4 Demonstration of Modelling Outcomes in a Simulation Workflow

FeMMe and RAJAG were both linearly scaled to a second female participant (hereafter “scaled FeMMe” and “scaled RAJAG”) with the OpenSim Scale Tool using the static trial (Seth et al., 2018). As a reference, a personalised model was built from this participant’s MR-derived bone geometries (Section 2.2; Fig. 2a). As her muscles were not segmented, this model was used only to compare marker errors and joint angles.

**Fig. 2:**
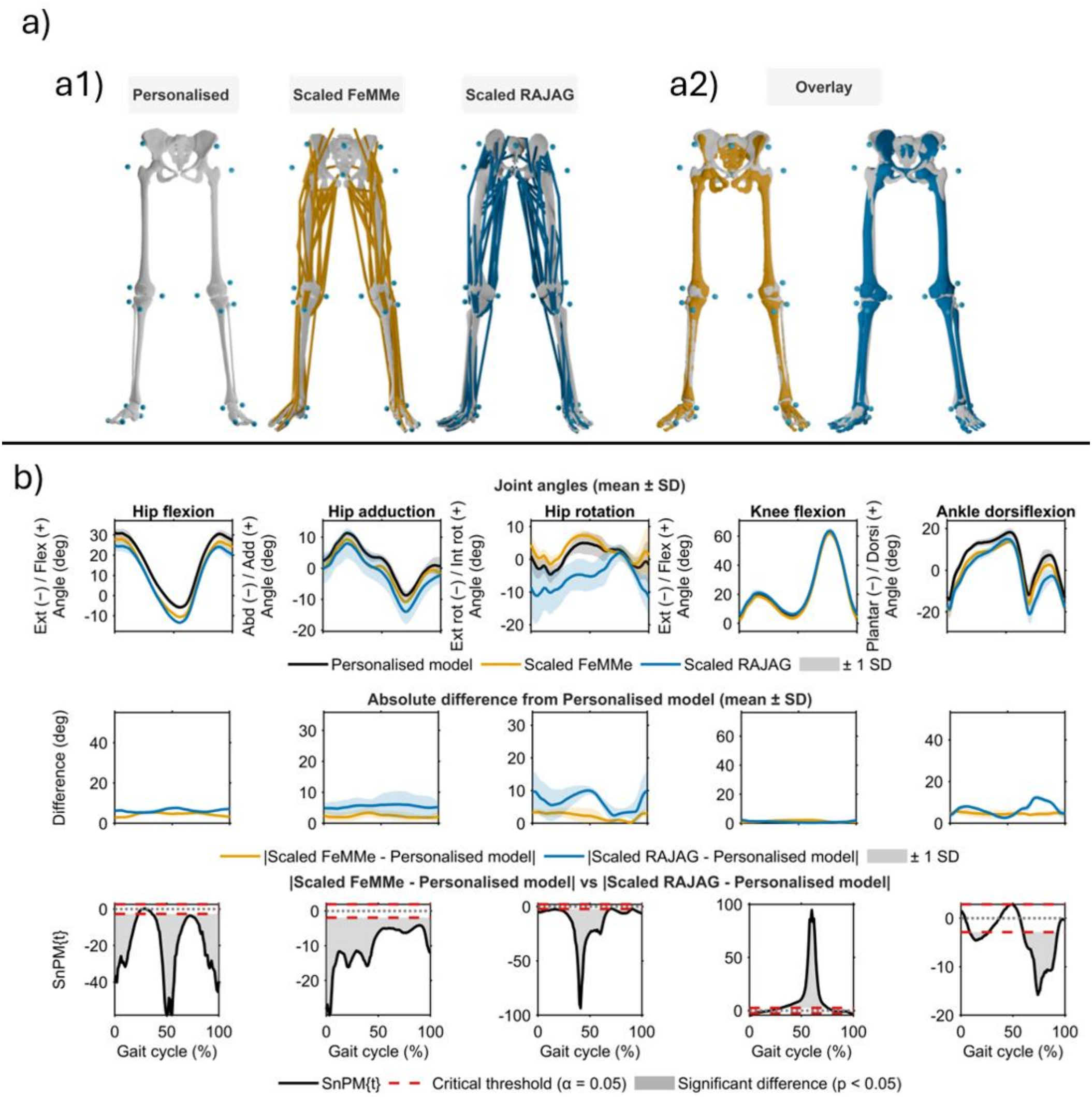
a) Visual representation of the models used in the model comparison. a1) Left: The Personalised model, built directly from the second participant’s own geometry (bones and markers only, no muscles). Middle: linearly scaled FeMMe. Right: linearly scaled RAJAG model. a2) Overlay of the bone geometries of the Personalised model (grey) with scaled FeMMe (orange, left) and scaled RAJAG (blue, right). b) Top row: mean joint angles with their ±1 SD intervals over 15 gait cycles, plotted against % gait cycle, for the Personalised model, Scaled FeMMe and scaled RAJAG. Hip flexion: (+) flexion, (-) extension; Hip adduction: (+) adduction, (-) abduction; Hip rotation: (+) internal, (-) external; Knee flexion: (+) flexion, (-) extension; Ankle flexion: (+) dorsiflexion, (-) plantarflexion. Middle row: absolute difference (mean ± SD) of scaled FeMMe and scaled RAJAG with respect to the Personalised model, shown on the same scale as the joint angles in the top row. Bottom row: SnPM{t} of the paired comparison of these absolute differences. Dashed lines indicate the critical thresholds (α = 0.05) and grey areas significant clusters.

### 2.5 Model Comparison

Root-mean-square (RMS) marker errors were obtained from IK for the static trial, the full sit-to-walk trials, and 15 gait cycles extracted from the walking phase of sit-to-walk (Zeni et al., 2008), and compared with a Friedman test and Holm-corrected Wilcoxon signed-rank tests (α = 0.05). Hip, knee, and ankle angles were time-normalised to the gait cycle, and the absolute differences of both scaled models from the Personalised model were compared with a paired t-test using statistical non-parametric mapping (SnPM; Pataky, 2010; α = 0.05). During sit-to-walk, from seat-off until the last foot left the force plates, joint moments were calculated with inverse dynamics and compared between the scaled models as the RMS difference between the mean curves of three trials. Muscle activations were estimated with static optimisation, minimising the sum of squared activations, and compared with surface EMG of five muscles (vastus lateralis, rectus femoris, gluteus medius, tibialis anterior, gastrocnemius medialis). EMG was band-pass filtered (10–450 Hz), rectified, low-pass filtered (6 Hz), and normalised to the maximum value obtained during unloaded functional MVC tasks (toe raises, heel raises, squats). Agreement in temporal pattern was quantified as the Pearson correlation between mean curves.

## 3. RESULTS

FeMMe could be scaled and used for IK, ID, and SO in a standard OpenSim workflow without modification. Simulations converged for all analysed frames, and reserve actuators remained below 5% of the peak joint moments in 95.1% of frames, exceeding this only briefly at seat-off.

All mean RMS marker errors remained below the commonly accepted threshold of 20 mm (Table 2; Hicks et al., 2015). Errors differed between models in all trials (static: χ^2^(2) = 6.6, p = 0.037; sit-to-walk: χ^2^(2) = 12.0, p = 0.002; gait: χ^2^(2) = 30.0, p < 0.001), but all differences were ≤ 2.5 mm. In the static trial, scaled RAJAG had a higher error than the Personalised model and scaled FeMMe (+0.6 and +0.8 mm; p_holm = 0.039). In sit-to-walk, scaled FeMMe had a higher error than the Personalised model and scaled RAJAG (+1.3 and +2.5 mm; p_holm ≤ 0.020), mainly during sitting (Supplementary Material S4). During gait, errors ranked scaled RAJAG < Personalised model < scaled FeMMe (0.7 mm steps; p_holm < 0.001).

**Table 2:** RMS marker error (mm) for static trial, the full sit-to-walk trial and the gait cycles, for the Personalised model, scaled FeMMe and scaled RAJAG.

|  | **Personalised** | **Scaled FeMMe** | **Scaled RAJAG** |
|---|---|---|---|
| ***Static trial (mean*** *± SD across frames) (mm)* | 4.5 ± 0.02<sup>c</sup> | 4.3 ± 0.02<sup>c</sup> | 5.1 ± 0.1<sup>ab</sup> |
| ***Dynamic trial – full sit-to-walk (mean*** *± SD across frames) (mm)* | 12.2 ± 4.6<sup>b</sup> | 13.4 ± 5.3<sup>ac</sup> | 10.9 ± 3.7<sup>b</sup> |
| ***Dynamic trial – walking (mean*** *± SD across gait cycles) (mm)* | 9.3 ± 0.3<sup>bc</sup> | 10.1 ± 0.3<sup>ac</sup> | 8.6 ± 0.2<sup>ab</sup> |

*Significantly different from the <sup>a</sup>Personalised model, <sup>b</sup> from scaled FeMMe, <sup>c</sup> from scaled RAJAG (Wilcoxon signed-rank tests, Holm corrected p< 0.05). Static SD values are given with two decimals to show the small variation across frames.*

Scaled FeMMe was significantly closer to the Personalised model than scaled RAJAG for hip adduction over the entire gait cycle (mean absolute difference 2.4° vs 5.5°), and over most of the cycle for hip flexion, hip rotation, and ankle dorsiflexion (Fig. 2b). Only for knee flexion scaled RAJAG was closer, over 30–75% of the cycle.

During sit-to-walk, joint moments differed most between scaled FeMMe and scaled RAJAG at the hip and least at the ankle (Fig. 3). The RMS difference ranged from 6.7-8.0 Nm for hip adduction to 1.0-2.0 Nm for ankle dorsiflexion, with intermediate values for hip flexion, hip rotation, and knee flexion (1.7-6.1 Nm).

**Fig. 3:**
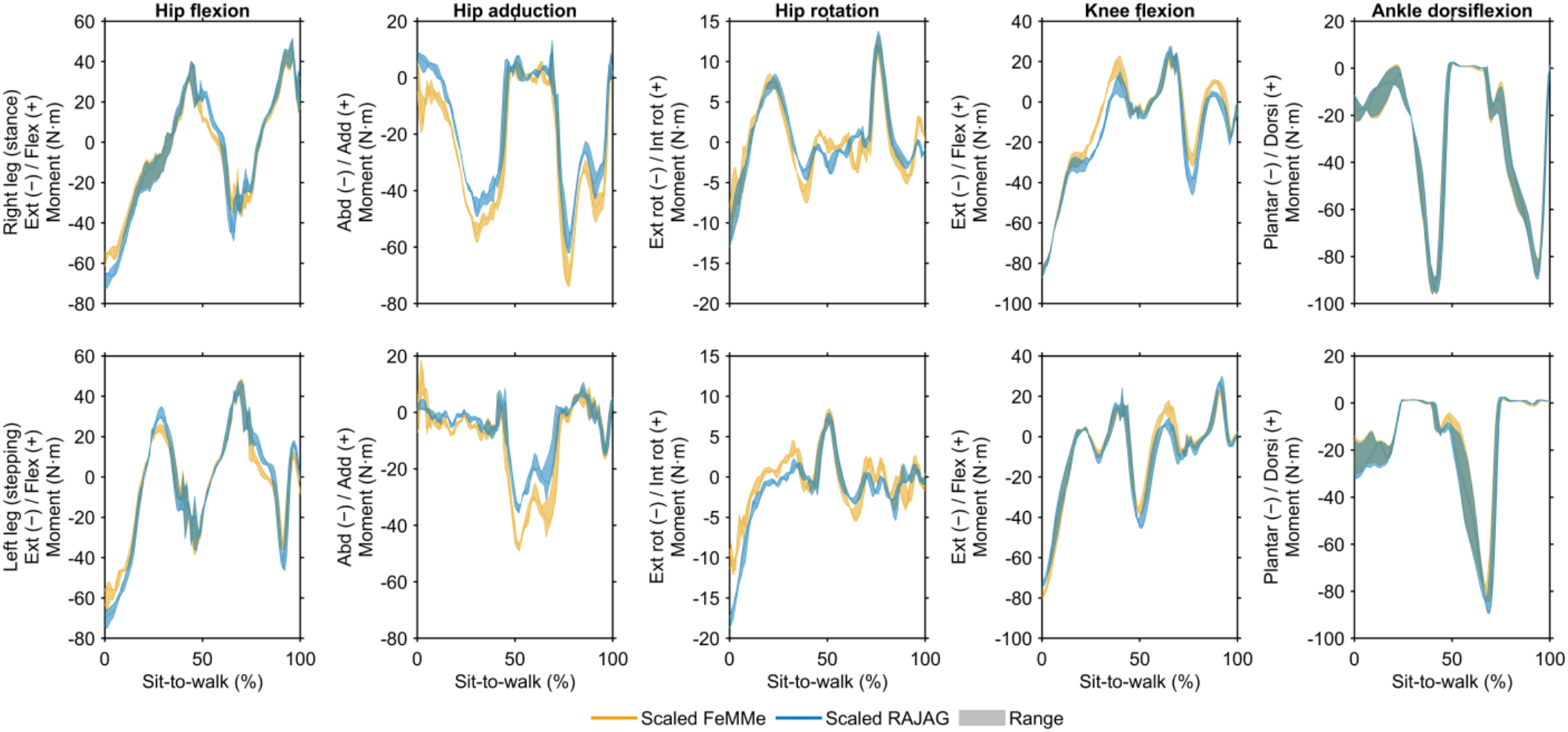
Joint moments of scaled FeMMe and scaled RAJAG during sit-to-walk, from seat-off until the participant left the force plates, for the right (stance) leg (top row) and the left (stepping) leg (bottom row). Shaded areas show the range of three repetitions. Thin lines show individual repetitions. Hip flexion: (+) flexion, (-) extension; Hip adduction: (+) adduction, (-) abduction; Hip rotation: (+) internal, (-) external; Knee flexion: (+) flexion, (-) extension; Ankle flexion: (+) dorsiflexion, (-) plantarflexion.

Neither model consistently agreed better with the measured EMG (Supplementary Material S6 & S7). Scaled RAJAG correlated more strongly for vastus lateralis (r = 0.74–0.95 vs 0.64–0.92), scaled FeMMe for gastrocnemius medialis (r = 0.19–0.44 vs 0.07–0.38). For rectus femoris, both models correlated well in the stepping leg (r = 0.74 and 0.79), but only scaled FeMMe in the stance leg (r = 0.67 vs 0.11). Gluteus medius and tibialis anterior correlations were weak for both models (r = −0.40 to 0.17).

## 4. DISCUSSION

FeMMe provides a female-based alternative to RAJAG that can be used in standard OpenSim workflows. Although scaled RAJAG had the lowest marker error during walking, scaled FeMMe better reproduced the hip kinematics of the Personalised model. Linear scaling of a male-based model does not capture the shape of the female pelvis and femur, so the hip joint centre may be located differently relative to the pelvic markers. This result agrees with Cueto Fernandez et al. (2026), who found larger differences in hip-spanning muscle moment arms in women between models morphed to match imaging-derived skeletons and linearly scaled versions, and with Stansfield and Kainz (2026), who found the largest improvements of their female model at the pelvis and hip. The FeMMe marker set may also contribute, as greater subcutaneous fat thickness in women, especially around the hips (Karastergiou et al., 2012), likely increases the offset between skin markers and underlying bony landmarks (Camomilla et al., 2017; Cappozzo et al., 1996). At the knee, both models deviated little from the Personalised model, within the range considered acceptable for gait analysis (McGinley et al., 2009). Which model approximates the individual knee better likely varies between individuals.

The hip moment differences between the scaled models are also likely related to hip joint centre location (Lenaerts et al., 2009), with segment inertial properties contributing as well (Rao et al., 2006). The thigh of scaled FeMMe is 30.6% heavier than that of scaled RAJAG, whose segment inertial properties derive from male-based regression equations (Anderson & Pandy, 1999; McConville et al., 1980). Relative to body mass, the thigh of scaled FeMMe exceeds the female reference value of de Leva (1996), whereas the thigh of scaled RAJAG is lighter than both the female and male reference values (Supplementary Material S8). The choice of model can thus affect estimated joint moments.

Agreement with the measured EMG varied between muscles, and as discrepancies occurred in both models, they are likely related to the simulation approach rather than to the model alone: static optimisation selects a single minimum-activation solution, whereas humans perform the same task with a wide range of co-contraction levels (Van der Kruk et al., 2022). For FeMMe, the muscle parameters are an additional source of uncertainty. The maximum isometric forces were derived from muscle volumes segmented by a single rater, about half of which fell outside the range reported for eight women by Handsfield et al. (2014; Supplementary Material S9), although the height and body mass of the FeMMe participant were within the range of these women. Such deviations affect estimated muscle forces and activations. In addition, optimal fibre lengths and tendon slack lengths were mapped from RAJAG, whose fibre lengths originate from elderly cadaveric specimens (Ward et al., 2009), as no female-specific references were available. Muscle-level outputs of FeMMe should therefore be interpreted with caution.

FeMMe is based on one woman and was demonstrated in one other female participant, so the comparisons describe model differences within one individual and should be repeated in more participants and tasks. A single template cannot capture anatomical variation across the female population, and FeMMe should be used with care in populations with notably different anatomy, such as older adults or people with bone deformities, for whom a personalised model remains preferable. Future work should refine the muscle parameters and add an upper body including breast tissue, which may influence lower-limb kinematics and kinetics (Coltman et al., 2026; Fong et al., 2022; Powell et al., 2023). FeMMe is made available as a starting point for sex-specific musculoskeletal modelling.

## CONFLICT OF INTEREST

The authors declare no conflict of interest.

## ACKNOWLEDGMENT

This work is supported by ERC Starting Grant Diversity Outside In, grant agreement No. 101221158.

## DATA AND MODEL AVAILABILITY

The FeMMe OpenSim model is openly available at (*https://github.com/BODIES-Lab-TU-Delft/FeMMe-msk-Model*). The MR imaging dataset is not publicly available due to privacy constraints.

## Notes

https://github.com/BODIES-Lab-TU-Delft/FeMMe-msk-Model

### Competing Interest Statement

The authors have declared no competing interest.

## REFERENCES

Andersen, M. S. (2021). Introduction to musculoskeletal modelling. In Computational modelling of biomechanics and biotribology in the musculoskeletal system (pp. 41–80). 10.1016/b978-0-12-819531-4.00004-3

Anderson, F. C., & Pandy, M. G. (1999). A Dynamic Optimization Solution for Vertical Jumping in Three Dimensions. Computer Methods in Biomechanics and Biomedical Engineering, 2(3), 201–231. 10.1080/10255849908907988

Arnold, A. S., Asakawa, D. J., & Delp, S. L. (2000). Do the hamstrings and adductors contribute to excessive internal rotation of the hip in persons with cerebral palsy? Gait & Posture, 11(3), 181–190. 10.1016/S0966-6362(00)00046-1

Arnold, E. M., Ward, S. R., Lieber, R. L., & Delp, S. L. (2010). A model of the lower limb for analysis of human movement. Annals of Biomedical Engineering, 38, 269–279. 10.1007/s10439-009-9852-5

Blemker, S. S., & Delp, S. L. (2005). Three-dimensional representation of complex muscle architectures and geometries. Annals of Biomedical Engineering, 33, 661–673. 10.1007/s10439-005-1433-7

Blender Development Team. (2026). Blender (Version 4.5.11) [Computer software]. https://www.blender.org

Brattström, H. (1964). Shape of the Intercondylar Groove Normally and in Recurrent Dislocation of Patella: A clinical and X-ray Anatomical Investigation. Acta Orthopaedica Scandinavica, 35(sup68), 1–148. 10.3109/ort.1964.35.suppl-68.01

Buford, W. L., Jr, Ivey, F. M., Jr, Malone, J. D., Patterson, R. M., Peare, G. L., Nguyen, D. K., & Stewart, A. A. (1997). Muscle balance at the knee--moment arms for the normal knee and the ACL-minus knee. IEEE transactions on rehabilitation engineering : a publication of the IEEE Engineering in Medicine and Biology Society, 5(4), 367–379. 10.1109/86.650292

Camomilla, V., Bonci, T., & Cappozzo, A. (2017). Soft tissue displacement over pelvic anatomical landmarks during 3-D hip movements. Journal Of Biomechanics, 62, 14–20. 10.1016/j.jbiomech.2017.01.013

Cappozzo, A., Catani, F., Leardini, A., Benedetti, M., & Della Croce, U. (1996). Position and orientation in space of bones during movement: experimental artefacts. Clinical Biomechanics, 11(2), 90–100. 10.1016/0268-0033(95)00046-1

Carbone, V., Fluit, R., Pellikaan, P., van der Krogt, M. M., Janssen, D., Damsgaard, M., Vigneron, L., Feilkas, T., Koopman, H. F. J. M., & Verdonschot, N. (2015). TLEM 2.0 – A comprehensive musculoskeletal geometry dataset for subject-specific modeling of lower extremity. Journal of Biomechanics, 48(5), 734–741. 10.1016/j.jbiomech.2014.12.034

Chandler, R. F., Clauser, C. E., McConville, J. T., Reynolds, H. M., & Young, J. W. (1975). Investigation of inertial properties of the human body (Report No. DOT HS-801 430). U.S. Department of Transportation, Washington, DC.

Chen, X., Sanchez, G. N., Schnitzer, M. J., & Delp, S. L. (2016). Changes in sarcomere lengths of the human vastus lateralis muscle with knee flexion measured using in vivo microendoscopy. Journal of Biomechanics, 49(13), 2989–2994. 10.1016/j.jbiomech.2016.07.013

Coltman, C. E., Brown, N. A., Lindsay, C., Mara, J., Bennett, M. J., Spratford, W. A., & Moore, I. S. (2026). Is trunk motion influenced by breast volume? The effect on joint moments at the hip, knee and ankle. Journal of Science and Medicine in Sport, 29(8), 927–933. 10.1016/j.jsams.2026.03.003

Cueto Fernandez, J., van de Steeg-Henzen, C., Schouten, A. C., Seth, A., & van der Kruk, E. (2026). MSK-Morph: An automated framework to systematically morph landmark-defined musculoskeletal models into subject-specific bone geometries. bioRxiv. 10.64898/2026.04.28.721455

D’Antonoli, T. A., Berger, L. K., Indrakanti, A. K., Vishwanathan, N., Weiss, J., Jung, M., Berkarda, Z., Rau, A., Reisert, M., Küstner, T., Walter, A., Merkle, E. M., Boll, D. T., Breit, H., Nicoli, A. P., Segeroth, M., Cyriac, J., Yang, S., & Wasserthal, J. (2025). TotalSegmentator MRI: Robust sequence-independent segmentation of multiple anatomic structures in MRI. Radiology, 314(2). 10.1148/radiol.241613

de Leva, P. (1996). Adjustments to Zatsiorsky-Seluyanov’s segment inertia parameters. Journal of Biomechanics, 29(9), 1223–1230. 10.1016/0021-9290(95)00178-6

Delp, S. L., Loan, J. P., Hoy, M. G., Zajac, F. E., Topp, E. L., & Rosen, J. M. (1990). An interactive graphics-based model of the lower extremity to study orthopaedic surgical procedures. IEEE Transactions on Biomedical Engineering, 37(8), 757–767. 10.1109/10.102791

Dostal, W. F., Soderberg, G. L., & Andrews, J. G. (1986). Actions of hip muscles. Physical Therapy, 66(3), 351–359. 10.1093/ptj/66.3.351

Fedorov, A., Beichel, R., Kalpathy-Cramer, J., Finet, J., Fillion-Robin, J. C., Pujol, S., Bauer, C., Jennings, D., Fennessy, F., Sonka, M., Buatti, J., Aylward, S., Miller, J. V., Pieper, S., & Kikinis, R. (2012). 3D Slicer as an image computing platform for the Quantitative Imaging Network. Magnetic resonance imaging, 30(9), 1323–1341. 10.1016/j.mri.2012.05.001

Fong, H. B., Nelson, A. K., Storey, J. E., Hinton, J., Puppa, M., McGhee, D., Greenwood, D., & Powell, D. W. (2022). Greater breast support alters trunk and knee joint biomechanics commonly associated with anterior cruciate ligament injury. Frontiers in Sports and Active Living, 4. 10.3389/fspor.2022.861553

Gouka, Y. (2025). Development of a Female-based Musculoskeletal Model of the Lower Extremity. Master’s thesis, Delft University of Technology. TU Delft Repository. https://resolver.tudelft.nl/uuid:cdeecb96-a27d-4493-8c10-f669e6cca2d1

Hainisch, R., Gfoehler, M., Zubayer-Ul-Karim, M., & Pandy, M. G. (2012). Method for determining musculotendon parameters in subject-specific musculoskeletal models of children developed from MRI data. Multibody System Dynamics, 28, 143–156. 10.1007/s11044-011-9289-0

Handsfield, G. G., Meyer, C. H., Hart, J. M., Abel, M. F., & Blemker, S. S. (2014). Relationships of 35 lower limb muscles to height and body mass quantified using MRI. Journal of Biomechanics, 47(3), 631–638. 10.1016/j.jbiomech.2013.12.002

Hewett, T. E., Myer, G. D., & Ford, K. R. (2006). Anterior cruciate ligament injuries in female athletes. The American Journal of Sports Medicine, 34(2), 299–311. 10.1177/0363546505284183

Hicks, J. L., Uchida, T. K., Seth, A., Rajagopal, A., & Delp, S. L. (2015). Is my model good enough? Best practices for verification and validation of musculoskeletal models and simulations of movement. Journal of Biomechanical Engineering, 137(2). 10.1115/1.4029304

Inman, V.T. (1976). The joints of the ankle. Williams & Wilkins.

Karastergiou, K., Smith, S. R., Greenberg, A. S., & Fried, S. K. (2012). Sex differences in human adipose tissues – the biology of pear shape. Biology of Sex Differences, 3, 13. 10.1186/2042-6410-3-13

Kewley, A., van Beesel, J., & Seth, A. (2026). OpenSim Creator: An interactive user interface for building OpenSim musculoskeletal models. Journal of Open Source Software, 11(117), 8284. 10.21105/joss.08284

Lai, A. K. M., Arnold, A. S., & Wakeling, J. M. (2017). Why are antagonist muscles co-activated in my simulation? A musculoskeletal model for analysing human locomotor tasks. Annals of Biomedical Engineering, 45(12), 2762–2774. 10.1007/s10439-017-1920-7

Lenaerts, G., Bartels, W., Gelaude, F., Mulier, M., Spaepen, A., Van der Perre, G., & Jonkers, I. (2009). Subject-specific hip geometry and hip joint centre location affects calculated contact forces at the hip during gait. Journal of Biomechanics, 42(9), 1246–1251. 10.1016/j.jbiomech.2009.03.037

Maarleveld, R., Veeger, H., Van Der Helm, F., Son, J., Lieber, R., & Van Der Kruk, E. (2025). What the PCSA? Addressing diversity in lower limb musculoskeletal models: Age- and sex-related differences in PCSA and muscle mass. Journal Of Biomechanics, 193, 112976. 10.1016/j.jbiomech.2025.112976

McConville, J. T., Churchill, T. D., Kaleps, I., Clauser, C. E., & Cuzzi, J. (1980). Anthropometric relationships of body and body segment moments of inertia (Report No. AFAMRL-TR-80-119). Air Force Aerospace Medical Research Laboratory, Wright-Patterson Air Force Base, OH.

McGinley, J. L., Baker, R., Wolfe, R., & Morris, M. E. (2009). The reliability of three-dimensional kinematic gait measurements: A systematic review. Gait & Posture, 29(3), 360–369. 10.1016/j.gaitpost.2008.09.003

Modenese, L., Ceseracciu, E., Reggiani, M., & Lloyd, D. G. (2016). Estimation of musculotendon parameters for scaled and subject specific musculoskeletal models using an optimization technique. Journal of Biomechanics, 49(2), 141–148. 10.1016/j.jbiomech.2015.11.006

Modenese, L., & Renault, J. (2021). Automatic generation of Case skeletal models of the lower limb from three-dimensional bone geometries. Journal of Biomechanics, 116, Article 110186. 10.1016/j.jbiomech.2020.110186

Neumann, D. A. (2010). Kinesiology of the hip: A focus on muscular actions. Journal of Orthopaedic & Sports Physical Therapy, 40(2), 82–94. 10.2519/jospt.2010.3025

Pataky, T. C. (2010). Generalized n-dimensional biomechanical field analysis using statistical parametric mapping. Journal of Biomechanics, 43(10), 1976–1982. 10.1016/j.jbiomech.2010.03.008

Powell, D. W., Fong, H. B., & Nelson, A. K. (2023). Increasing breast support is associated with altered knee joint stiffness and contributing knee joint biomechanics during treadmill running. Frontiers in Sports and Active Living, 5:1113952. 10.3389/fspor.2023.1113952

Rajagopal, A., Dembia, C. L., DeMers, M. S., Delp, D. D., Hicks, J. L., & Delp, S. L. (2016). Full-body musculoskeletal model for muscle-driven simulation of human gait. IEEE Transactions on Biomedical Engineering, 63(10), 2068–2079. 10.1109/tbme.2016.2586891

Rao, G., Amarantini, D., Berton, E., & Favier, D. (2006). Influence of body segments’ parameters estimation models on inverse dynamics solutions during gait. Journal of Biomechanics, 39(8), 1531–1536. 10.1016/j.jbiomech.2005.04.014

Seth, A., Hicks, J.L., Uchida T.K., Habib, A., Dembia C.L., Dunne J.J., Ong, C.F., DeMers M.S., Rajagopal A., Millard M., Hamner, S.R., Arnold, E.M., Yong J.R., Lakshmikanth, S.K., Sherman M.A., Ku J.P., & Delp, S.L. (2018). OpenSim: SImulating musculoskeletal dynamics and neuromuscular control to study human and animal movement. PLoS Computational Biology, 14(7), 10.1371/journal.pcbi.1006223

Smith, F. W., & Smith, P. A. (2002). Musculoskeletal differences between males and females. Sports Medicine and Arthroscopy Review, 10(1), 98–100. 10.1097/00132585-200210010-00014

Smith, G. I., & Mittendorfer, B. (2015). Sexual dimorphism in skeletal muscle protein turnover. Journal of Applied Physiology, 120(6), 674–682. 10.1152/japplphysiol.00625.2015

Stansfield, E., & Kainz, H. (2026). A female population-averaged musculoskeletal model outperforms conventional male-based generic models in simulating female gait. bioRxiv. 10.64898/2026.08.23.746509

Stein, M. J., Fischer, B., Bohmann, P., Ahrens, W., Berger, K., Brenner, H., Günther, K., Harth, V., Heise, J., Karch, A., Klett-Tammen, C. J., Koch-Gallenkamp, L., Krist, L., Lieb, W., Meinke-Franze, C., Michels, K. B., Mikolajczyk, R., Nimptsch, K., Obi, N., … Sedlmeier, A. M. (2024). Differences in anthropometric measures based on sex, age, and health status: Findings from the German National Cohort (NAKO). Deutsches Ärzteblatt International. 10.3238/arztebl.m2024.0016

Steininger, K. M., McCain, E. M., Shea, B. S., Luk, A., & Blemker, S. S. (2026). Sex-specific, subject-specific modeling reveals anatomical drivers of hip adductor moment arms. Journal Of Biomechanics, 202, 113309. 10.1016/j.jbiomech.2026.113309

Uhlrich, S. D., Jackson, R. W., Seth, A., Kolesar, J. A., & Delp, S. L. (2022). Muscle coordination retraining inspired by musculoskeletal simulations reduces knee contact force. Scientific Reports, 12, 9842. 10.1038/s41598-022-13386-9

van der Kruk, E., Strutton, P., Koizia, L. J., Fertleman, M., Reilly, P., & Bull, A. M. J. (2022). Why do older adults stand-up differently to young adults?: Investigation of compensatory movement strategies in sit-to-walk. npj Aging, 8, 13. 10.1038/s41514-022-00094-x

Walker, P. S., Kurosawa, H., Rovick, J. S., & Zimmerman, R. A. (1985). External knee joint design based on normal motion. Journal of Rehabilitation Research and Development, 22(1), 9–22.

Walker, P.S., J.S. Rovick, and D.D. Robertson (1988). The Effect of Knee Brace Hinge Design and Placement on Joint Mechanics. J. Biomech. 21: 965–974.

Ward, S. R., Eng, C. M., Smallwood, L. H., & Lieber, R. L. (2009). Are current measurements of lower extremity muscle architecture accurate? Clinical Orthopaedics and Related Research, 467(4), 1074–1082. 10.1007/s11999-008-0594-8

Wesseling, M., De Groote, F., Bosmans, L., Bartels, W., Meyer, C., Desloovere, K., & Jonkers, I. (2016a). Subject-specific geometrical detail rather than cost function formulation affects hip loading calculation. Computer Methods in Biomechanics and Biomedical Engineering, 19(14), 1475–1488. 10.1080/10255842.2016.1154547

Wesseling, M., De Groote, F., Meyer, C., Corten, K., Simon, J.-P., Desloovere, K., & Jonkers, I. (2016b). Subject-specific musculoskeletal modelling in patients before and after total hip arthroplasty. Computer Methods in Biomechanics and Biomedical Engineering, 19(15), 1683–1691. 10.1080/10255842.2016.1181174

Winby, C., Lloyd, D., & Kirk, T. (2008). Evaluation of different analytical methods for subject-specific scaling of musculotendon parameters. Journal of Biomechanics, 41(8), 1682–1688. 10.1016/j.jbiomech.2008.03.008

Zeni, J. A., Jr., Richards, J. G., & Higginson, J. S. (2008). Two simple methods for determining gait events during treadmill and overground walking using kinematic data. Gait & Posture, 27(4), 710–714. 10.1016/j.gaitpost.2007.07.007

