## Supplementary Material for "FeMMe: A Female-Based Musculoskeletal Model of the Lower Limb"

#### Section 1: Nomenclature

*Table S1: Nomenclature*

| Abbreviation | Definition |
| --- | --- |
| ACL | Anterior Cruciate Ligament |
| COM | Centre of Mass |
| $F_{iso,max}$ | Maximum Isometric Force |
| ID | Inverse Dynamics |
| IK | Inverse Kinematics |
| JRF | Joint Reaction Force |
| MR(I) | Magnetic Resonance (Images) |
| OFL | Optimal fibre length |
| $PA_{ofl}$ | Pennation Angle at optimal fibre length |
| PCSA | Physiological Cross-Sectional Area |
| RMS | Root Mean Square |
| RAJAG | Rajagopal model |
| SD | Standard Deviation |
| SO | Static Optimization |
| SPM | Statistical Parametric Mapping |
| TSL | Tendon slack length |
| FeMMe | Female model named FeMMe |

#### Section 2: Anthropometrics

*Table S2: Euclidean Distance Analysis*

| Participant | Age | Height (cm) | Z-score height | Weight (kg) | Z-score weight | Body fat (%) | Z-score body fat % | Euclidean Distance |
| --- | --- | --- | --- | --- | --- | --- | --- | --- |
| *1* | 29 | 171.0 | -0.442092 | 64.5 | 0.174913 | 34.3 | 1.094151 | 1.245306 |
| *2* | 26 | 174.0 | 0.289646 | 57.9 | -0.994125 | 22.5 | -1.37685 | 3.023484 |
| *3* | 27 | 180.0 | 1.753122 | 68.3 | 0.847995 | 33.3 | 0.884744 | 3.127129 |
| *4* | 30 | 169.0 | -0.807961 | 72.5 | 1.591928 | 36.2 | 1.492024 | 1.426137 |
| *5* | 31 | 165.5 | -1.783611 | 55.5 | -1.419229 | 26.6 | -1.41923 | 2.430637 |
| *6* | 24 | 172.0 | -0.198179 | 63.4 | -0.019927 | 25.4 | -0.76957 | 1.856898 |
| *7* | 26 | 174.5 | 0.411603 | 68.2 | 0.830282 | 30.0 | 0.193701 | 1.778557 |
| *8* | 32 | 176.0 | 0.777472 | 57.8 | -1.011837 | 24.3 | -0.999992 | 3.128763 |
| *Std* | | 4.099829 | | 5.64567 | | 4.775393 | | |
| *Mean* | | 172.8125 | | 63.5125 | | 29.075 | | |
| *Reference* | | 167.3 | | 67.8 | | 31.3 | | |
| *Reference z score* | | -1.344568437 | | 0.759432 | | 0.46593 | | |

The z-scores were calculated with: $Z_{score} = \frac{x - \bar{x}}{std}$

where std is the standard deviation.

The Euclidean distance (ED) was calculated as:

$$ED = \sqrt{(z_{score,1} - z_{score,ref,1})^2 + (z_{score,2} - z_{score,ref,2})^2 + (z_{score,3} - z_{score,ref,3})^2}$$

The subject with the smallest ED was chosen as the basis for the model.

#### Section 3: Density

A literature search was completed to determine which density values should be used for different tissue types (Table S3).

For bone density 1.186 $g/cm^3$ was chosen (Meema & Meema, 1978), because this study looked at only women and in the same age category as the chosen subject.

For muscle density, the value of the study of Novak et al. (2020) was preferred, as this study evaluated at only women, with an age category matching the most to the selected subject in this study. However, it was believed that the value of 0.0771 $g/cm^3$ was too low and should be at least bigger than the fat density value. The mean value of the muscle densities of the remaining studies was taken (excluding Novak et al., and Baker et al. (2014) and was 1.095 $g/cm^3$ (only humans).

*Table S3: Overview density literature*

| Publication | Sex | Number of participants | Age | Bone density (g/cm3) | Muscle density (g/cm3) | Skin density (g/cm3) | Fat density (g/cm3) | Segment density (g/cm3) |
|---|---|---|---|---|---|---|---|---|
| *Martin, Mungiole, Marzke, & Longhill (1989)* | Baboons (not humans) | - | - | 1.705 | 1.067 | - | - | 1.124 |
| *Clauser, McConville & Young (1969)* | Men (cadaver) | 135 | 39-55yr | 1.800 (compact), 1.105 (cancellous) | 1.087 | 1.102 | 0.961 | - |
| *Meema & Meema (1978)* | Women | 56<br>58 | 20-29<br>30-39 | 1.186 (cortical)<br>1.179 (cortical) | - | - | - | - |
| *Novak et al. (2020)* | Women | 23 | 19.2-27.6 yr | 1.152 (cortical) | 0.0771 | - | - | - |
| *Dempster & Gaughran (1967)* | Men (cadaver) | 61 | 52-83 yr | - | - | - | - | Whole body: 1.003<br>Thigh: 1.0401<br>Shank: 1.0789<br>Foot: 1.0664 |
| *Erdmann & Gos (1990)* | Men and women (cadaver) | 50 | 20-40 yr | - | 1.178 | 1.125 | 0.938 (subcutaneous) | - |
| *Baker et al. (2014)* | Men and women | 239 M and 261 W | 21-78 yr | - | 0.0746 | - | - | - |
| *Ward & Lieber (2005)* | - | 3 living, 6 cadaver | Living: 59 mean, cadaver: 78 mean. | - | 1.055-1.112 | - | - | - |
| *Drillis, Contini & Bluestein (1964)* | Female | 2 cadavers | - | - | - | - | - | Thigh: 1.0686<br>Shank: 1.1102<br>Foot: 1.0893 |
| *Erdmann (1997)* | Men | 15 | 20-40 yr | - | - | - | - | Pelvis: 1.077<br>Muscle, fat, skin pelvis: 1.035 |

| | | | | | | | | |
|---|---|---|---|---|---|---|---|---|
| *Mendez & Keys (1960) [1]* | Canine and Rabbit | - | - | - | 1.0597 | - | - | - |
| *Drillis & Continni (1966) [2]* | Men | 12 | ‘young’ | - | - | - | - | Thigh: 1.089<br>Calf: 1.095<br>Foot: 1.107 |

Only two studies looked at both fat and skin densities. As fat and skin were segmented together as one tissue, the mean of the fat (0.938 $g/cm^3$) and skin (1.125 $g/cm^3$) densities was used (Erdmann & Gos, 1990), resulting in a fat/skin density of 1.0315 $g/cm^3$.

[1]: Mentioned in Ward & Lieber (2005), but no access (and hard to find). Mendez, J. and Keys, A. (1960) Density and Composition of Mammalian Muscle. Metabolism, 9, 184-188.

[2]: Values mentioned in Clauser et al. (1969), but no access to original article: Drillis, Rudolfs and Renato Contini. 1966.Body Segment Parameters, Office of Vocational Rehabilitation, Department of Health, E


Baker, J. F., Von Feldt, J., Mostoufi-Moab, S., Noaiseh, G., Taratuta, E., Kim, W., & Leonard, M. B. (2014). Deficits in muscle mass, muscle density, and modified associations with fat in rheumatoid arthritis. *Arthritis Care & Research*, *66*(11), 1612–1618. https://doi.org/10.1002/acr.22328

Clauser C.E., McConville J.T., & Young J.W. (1969). Weight, volume, and center of mass of segments of the human body. Aerospace Medical Research Labs, NASA. https://ntrs.nasa.gov/citations/19700027497 (at page 96)

Dempster, W. T., & Gaughran, G. R. L. (1967). Properties of body segments based on size and weight. *American Journal of Anatomy*, *120*(1), 33–54. https://doi.org/10.1002/aja.1001200104

Drillis, Contini, & Bluestein (1964). Body segment parameters: a survey of measurements techniques. *Artificial limbs*.

Erdmann (1997). Geometric and inertial data of the trunk in adult males. *Journal of Biomechanics, 30(17), 679-688*. https://doi.org/10.1016/S0021-9290(97)00013-4

Erdmann W.S., & Gos T. (1990). Density of trunk tissues of young and medium age people. *Journal of Biomechanics, 23(9), 945-947*. https://doi.org/10.1016/0021-9290(90)90360-F

Martin P.E., Mungiole M., Marzke M.W, & Longhill J.M. (1989). The use of magnetic resonance imaging for measuring segment inertial properties. *Journal of Biomechanics, 22(4), 367-369, 371-376.* https://www.sciencedirect.com/science/article/pii/0021929089900511

Meema, H. E., & Meema, S. (1978). Compact bone mineral density of the normal human radius. *Acta Radiologica Oncology Radiation Physics Biology*, *17*(4), 342–352. https://doi.org/10.3109/02841867809127938

Novak, D., Forsander, G., Kristiansen, E., Svedlund, A., Magnusson, P., & Swolin-Eide, D. (2020). Altered cortical bone strength and lean mass in young women with long-duration (19 years) type 1 diabetes. *Scientific Reports*, *10*(1). https://doi.org/10.1038/s41598-020-78853-7

Ward S.R., & Lieber R.L., (2005). Density and hydration of fresh and fixed human skeletal muscle. *Journal of Biomechanics, 38(11), 2317-2320*. https://doi.org/10.1016/j.jbiomech.2004.10.001

#### Section 4: Heatmaps marker errors

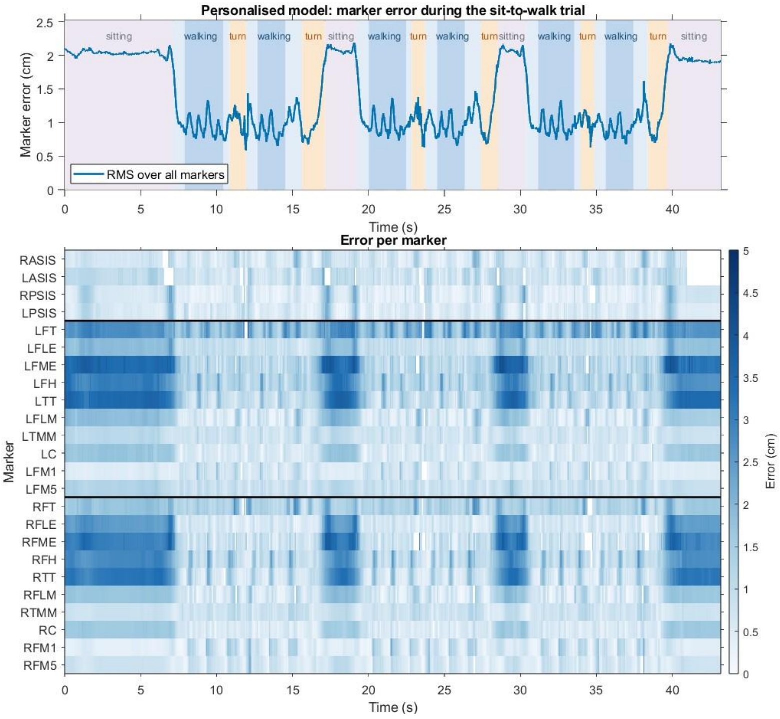



*Fig. S4.1: Marker error of the Personalised model during sit-to-walk trial. Top: root mean square (RMS) error over all markers. Shaded indicate sitting (purple), walking (blue) and turning (orange). Dark blue areas indicate the steady-state gait cycles included in the analysis. Bottom: error per marker, with markers grouped into pelvis, left leg and right leg. White areas indicate frames in which a marker was missing.*

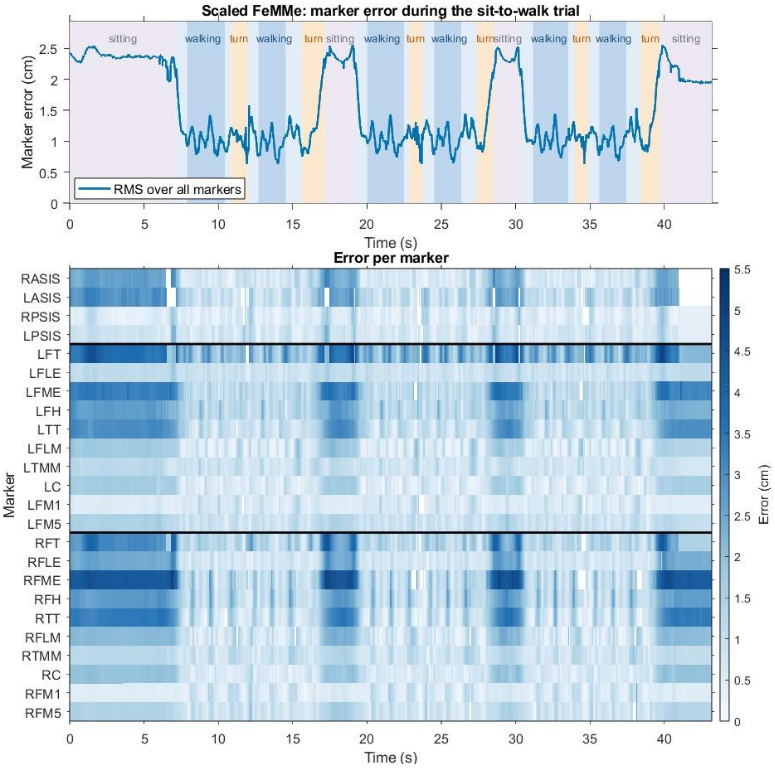



*Fig. S4.2: Marker error of the scaled FeMMe model during sit-to-walk trial. Top: root mean square (RMS) error over all markers. Shaded indicate sitting (purple), walking (blue) and turning (orange). Dark blue areas indicate the steady-state gait cycles included in the analysis.*

*Bottom: error per marker, with markers grouped into pelvis, left leg and right leg. White areas indicate frames in which a marker was missing.*

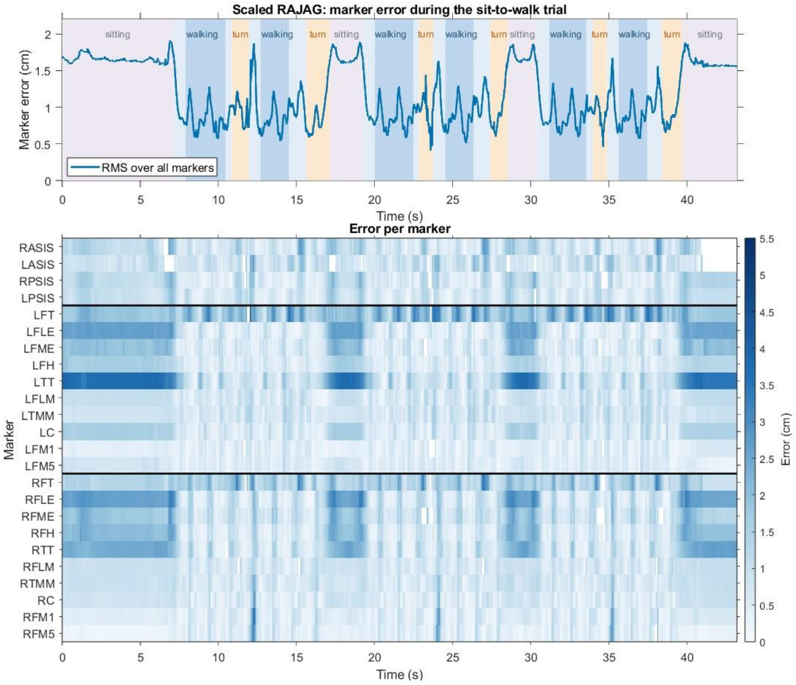



*Fig. S4.3: Marker error of the scaled RAJAG model during sit-to-walk trial. Top: root mean square (RMS) error over all markers. Shaded indicate sitting (purple), walking (blue) and turning (orange). Dark blue areas indicate the steady-state gait cycles included in the analysis. Bottom: error per marker, with markers grouped into pelvis, left leg and right leg. White areas indicate frames in which a marker was missing.*

#### Section 5: SnPM Joint angles

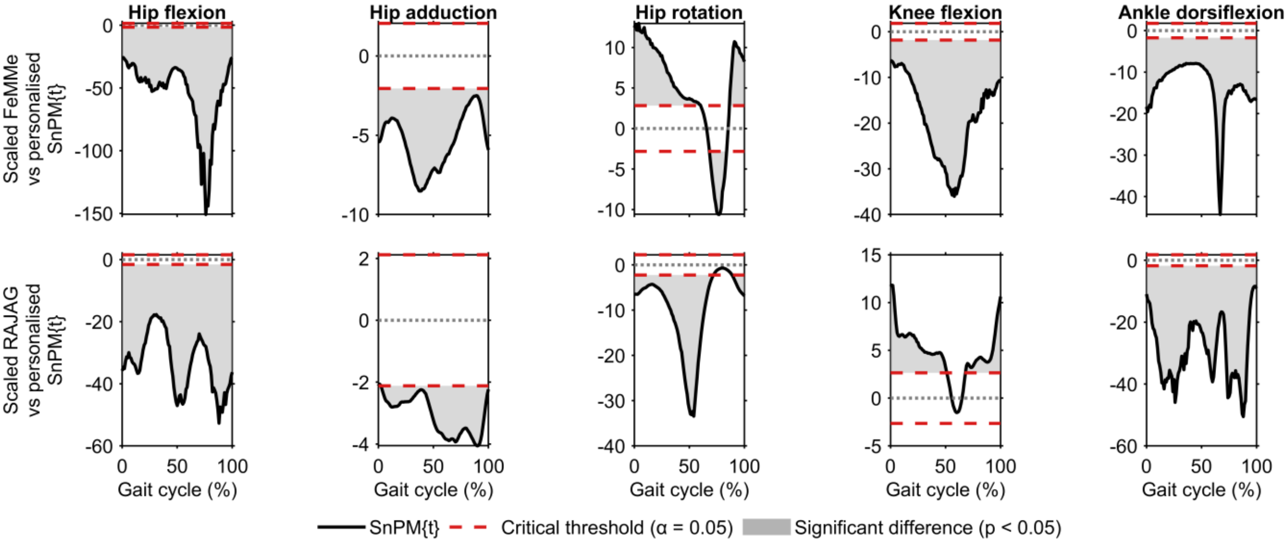



*Fig S5: Statistical non-parametric mapping (SnPM) of the joint angles of scaled FeMMe (top) and scaled RAJAG (bottom) compared with the Personalised model over the gait cycle (n= 15 gait cycles). Dashed lines indicate the critical thresholds ($\alpha = 0.05$) and grey areas significant clusters.*

#### Section 6: Pearson Correlation

*Table S6: Pearson correlation (r) between EMG and simulated activation during sit-to-walk.*

| Muscle | Scaled FeMMe, stepping | Scaled FeMMe, stance | Scaled RAJAG, stepping | Scaled RAJAG, stance |
| --- | --- | --- | --- | --- |
| *Vastus lateralis* | 0.92 | 0.64 | 0.95 | 0.74 |
| *Gastrocnemius medialis* | 0.19 | 0.44 | 0.07 | 0.38 |
| *Gluteus medius* | -0.14 | -0.40 | 0.17 | 0.06 |
| *Rectus femoris* | 0.74 | 0.67 | 0.79 | 0.11 |
| *Tibialis anterior* | -0.25 | -0.39 | 0.08 | -0.15 |

#### Section 7: Muscle activations

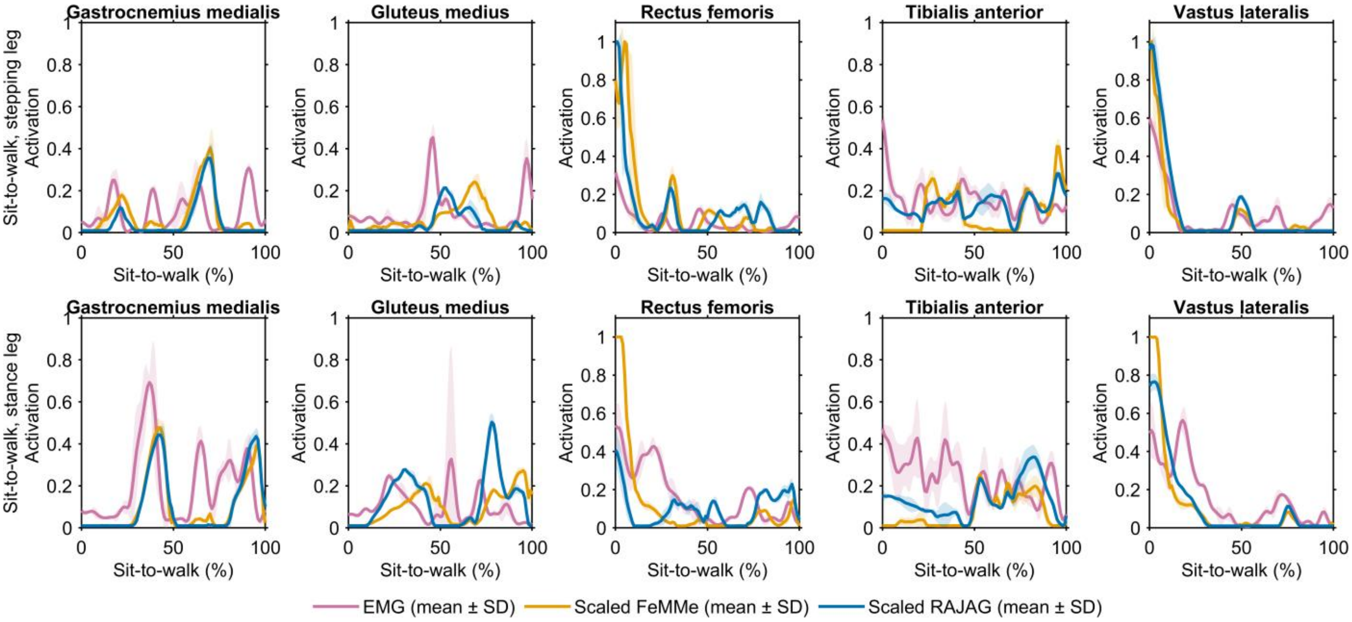


*Fig. S7.1: Muscle activations from static optimisation of scaled FeMMe and scaled RAJAG (mean ± SD, 3 repetitions per leg) and MVC-normalised EMG (purple) during sit-to-walk, from seat-off until the participant left the force plates, for gastrocnemius medialis, gluteus medius, rectus femoris, tibialis anterior, and vastus lateralis.*

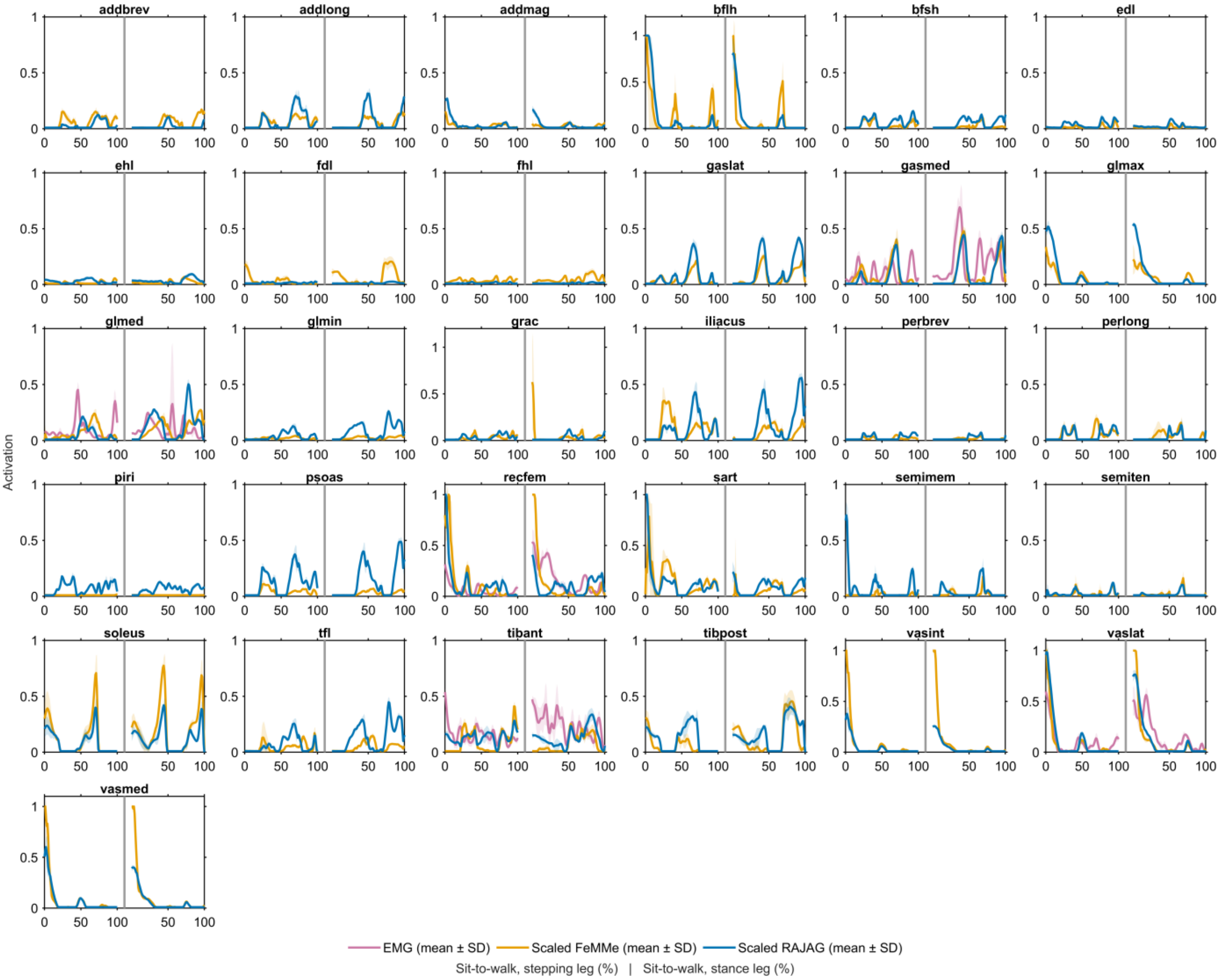


*Fig. S7.2: Static optimisation activations of scaled FeMMe and scaled RAJAG (mean ± SD) for all muscles during sit-to-walk, from seat-off until the participant left the force plates. In each panel, the left part shows the stepping (left) leg and the right part of the stance (right) leg, separated by the grey vertical line (n = 3 repetitions per leg). For the five muscles with EMG recordings (gastrocnemius medialis, gluteus medius, rectus femoris, tibialis anterior, and vastus lateralis), the MVC-normalised EMG is shown in purple.*

### Section 8: Segment masses

The segment masses of FeMMe were computed from the bone, muscle and fat/skin meshes of the participant and literature tissue densities (Supplementary Material S3). Table S8 compares the segment masses of both scaled models, as absolute values and relative to body mass (BM), with the reference values of de Leva (1996). Notable differences include a 30.6% higher femur mass and of 215.6% higher talus mass in scaled FeMMe compared to scaled RAJAG, reflecting the subject-specific geometry of the female MR dataset. The calcaneus mass was 49.1% lower in FeMMe.

*Table S8: Segment masses of scaled FeMMe and scaled RAJAG (participant body mass 68.3 kg), compared with the female and male reference values of de Leva (1996).*

| Segment | Scaled FeMMe kg (% BM) | Scaled RAJAG kg (% BM) | Difference (%)[a] | De Leva (1996)<br>Female / male (% BM) |
| ---: | --- | --- | --- | --- |
| *Pelvis* | 11.59 (17.0) | 10.68 (15.6) | +8.6 | - |
| *Femur* | 11.01 (16.1) | 8.43 (12.3) | +30.6 | 14.8 / 14.2 |
| *Patella* | 0.10 (0.1) | 0.08 (0.1) | +27.1 | - |
| *Tibia* | 3.87 (5.7) | 3.36 (4.9) | +15.0 | 4.8 / 4.3 |
| *Talus* | 0.29 (0.4) | 0.09 (0.1) | +215.6 | - |
| *Calcaneus* | 0.58 (0.8) | 1.13 (1.7) | -49.1 | - |
| *Toes* | 0.29 (0.4) | 0.20 (0.3) | +46.8 | - |
| *Foot (talus + calcaneus + toes)* | 1.15 (1.7) | 1.42 (2.1) | -19.0 | 1.3 / 1.4 |
| ***Total*** | 43.85 (64.2) | 37.26 (54.6) | +17.7 | - |

*Values are per side. The total includes both sides. BM: body mass. [a]Difference % = (scaled FeMMe – scaled RAJAG) / scaled RAJAG * 100 %.*


de Leva, P. (1996). Adjustments to Zatsiorsky-Seluyanov’s segment inertia parameters. *Journal of Biomechanics, 29*(9), 1223–1230. https://doi.org/10.1016/0021-9290(95)00178-6

### Section 9 Muscle volumes

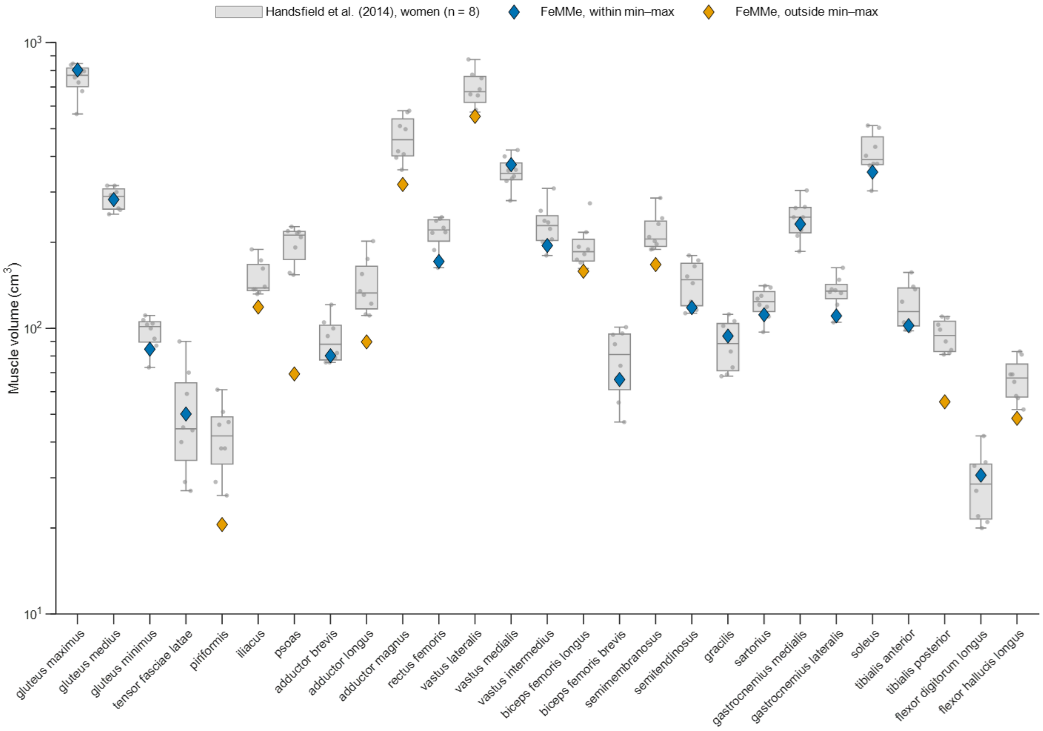


*Figure S9: Overview of the individual’s (female) muscle volumes left (L), mean of left and right (mean) and right (R) compared to the reference dataset of Handsfield et al. (2014) (n = 8 females).*


Handsfield, G. G., Meyer, C. H., Hart, J. M., Abel, M. F., & Blemker, S. S. (2014). Relationships of 35 lower limb muscles to height and body mass quantified using MRI. *Journal of Biomechanics*, *47*(3), 631–638. https://doi.org/10.1016/j.jbiomech.2013.12.002
